# Drosophila Drug Interaction Assay: a Novel Behavioral Platform for Phenotyping Amphetamine Use Disorder in *Drosophila Melanogaster*

**DOI:** 10.64898/2026.12.22.776168

**Authors:** Caleb S. Rowe, Hunter Goffinett, Cesar E. Hernandez, Branden Duyvestyn, Angela M. Carter, Mark Bolding, Aurelio Galli

## Abstract

Amphetamine (AMPH) Use Disorder (AUD) affects millions worldwide despite severe health, social, and economic consequences. To study the etiology of AUD, scientists have developed multiple mammalian behavioral models. Most of these models are expensive, complex, and ethically challenging. To address these barriers and enable large-scale genetic, molecular and pharmacological studies, we developed the *Drosophila* Drug Interaction Assay (DDIA) to model bingeing, craving, and escalation of AMPH interactions in *Drosophila melanogaster*. DDIA provides a simple, genetically tractable translational model of AUD in flies. In the DDIA, the fly interactions with sucrose (food) solutions ± AMPH are quantified to capture metrics that investigate escalation, binge, and cravings seen in the presence of AMPH. In *Drosophila*, AMPH elicited escalating, bingeing and cravings-like phenotypes compared to sucrose controls, characterized by progressive changes in four metrics describing their drug interactions: total amount of interaction, total number of interactions, maximum interaction within interaction bouts, and latency to maximum interaction within interaction bouts. We show that repeated AMPH exposures causes these metrics to change over time. These patterns align with mammalian behaviors associated with AMPH use, supporting the possibility that evolutionarily conserved mechanisms can drive some AUD-associated phenotypes independently of complex neural circuitry organization. Thus, *Drosophila* represents a highly tractable genetic model for dissecting AUD’s molecular mechanisms with high translational validity. DDIA’s cost-effectiveness and scalability could facilitate rapid genetic and pharmacological screening, thereby accelerating discovery of novel therapeutic targets for the treatment of AUD.

**Key Points:**

- We developed the *Drosophila* Drug Interaction Assay (DDIA) to model bingeing, craving, and escalation of amphetamine interactions in *Drosophila melanogaster*.
- Our MATLAB software package derives metrics that illustrate that upon repeated AMPH exposures, flies interact with the food containing amphetamine more overall, more frequently, with larger maximum interactions within interaction bouts, and with a shorter latency to that maximum within interactions bouts.
- DDIA’s cost-effectiveness and scalability could facilitate rapid genetic and pharmacological screening, thereby accelerating discovery of novel therapeutic targets for the treatment of amphetamine use disorders.

## Introduction

Amphetamine (AMPH) use disorder (AUD) is a chronic, relapsing brain disorder characterized by compulsive drug-seeking and intake that persists despite devastating health, social, and economic consequences. AUD is framed as a self-perpetuating cycle of three interconnected stages: 1) escalation of drug use, where the drug dysregulates brain circuits leading to its escalated intake; 2) withdrawal, marked among others, by activation of brain regions such as the amygdala, leading to dysphoria and anxiety that drive negative reinforcement; and 3) preoccupation/anticipation, involving executive function deficits that impair impulse control and fuel cravings, creating a feed-forward loop sustaining vulnerability to relapse(Koob and Volkow 2016, Uhl, Koob et al. 2019, Nestler 2025). In the US alone, methamphetamine contributed to over 1.2 million hospital stays between 2003 and 2015, with rising overdose deaths underscoring its public health burden (Han, Compton et al. 2021).

AMPHs act primarily by reversing the dopamine (DA) transporter (DAT) function, increasing both synaptic and volumetric DA to induce hyperlocomotion, preference, and reinforcement, promoting the onset of AUD(Khoshbouei, Wang et al. 2003, Robertson, Matthies et al. 2009, Hamilton, Belovich et al. 2014, Belovich, Aguilar et al. 2021, Shekar, Mabry et al. 2023). However, the study of AUD faces significant challenges, including heterogeneity in human symptoms, ethical constraints on drug administration in humans, and limitations in mammalian models like rodents, which require invasive procedures and long experimental timelines(Spanagel 2017). These barriers hinder scalability for high-throughput genetic and pharmacological screens essential for identifying novel therapeutic targets.

To curtail these barriers, the fruit fly, *Drosophila melanogaster*, emerges as a compelling alternative model for investigating AUD, offering a simpler nervous system with known connectivity(Dorkenwald, Matsliah et al. 2024), conserved neurotransmitter pathways across species, unparalleled genetic tractability, ethical advantages over mammals, and orders of magnitude greater economic viability for large-scale studies(Verheyen 2022). Approximately 75% of human disease-associated genes have functional orthologs in *Drosophila*(Yamamoto and Seto 2014). This conservation encompasses pathways central to AUD, such as transporters (*e.g.* DAT), receptors (*e.g.*, Dop1R1), synaptic vesicular proteins (*e.g.* vesicular monoamine transporter (VMAT)), signaling pathways (*e.g.* cAMP/PKA) and feeding pathways (*e.g.* insulin-like peptides, and glucagon-like hormones). Additionally, there is a wide range of tools for targeted genetic manipulation, such as CRISPR and GAL4/UAS systems, for dissecting molecular and neuroanatomical circuitry(Ugur, Chen et al. 2016). Flies also present translationally and mechanistically conserved sensorimotor and reward responses to psychostimulants(Hamilton, Belovich et al. 2014, Belovich, Aguilar et al. 2021, Cummins-Beebee, Chvilicek et al. 2023, Shekar, Mabry et al. 2023, Mabry, Cao et al. 2025). These conserved responses to psychostimulants in flies has been recently reviewed by Philyaw and collaborators(Philyaw, Rothenfluh et al. 2022).

Decades of fly behavioral data on psychostimulant responses have been re-interpreted in recent years by mapping the dynamic phenomena of substance use disorder (SUD) onto fly models involving psychostimulant responses; emerging technological advances are now enabling researchers to operationalize experiments that extend beyond the fly’s well-characterized stage of early drug exposure(Peru Y Colón De Portugal, Ojelade et al. 2014, Filošević, Al-Samarai et al. 2018, Mishra, Yang et al. 2021, Rigo, Filošević et al. 2021). Specifically, prior work has demonstrated that flies exhibit progressively heightened responses to a variety of drugs (*e.g.* sensitization and preference)(McClung and Hirsh 1999, Filošević, Al-Samarai et al. 2018, Belovich, Aguilar et al. 2021, Shekar, Mabry et al. 2023), differences in naïve sensitivity(Baker, Carbone et al. 2021, Shekar, Mabry et al. 2023, Mabry, Cao et al. 2025), voluntary preferential administration despite initial aversion(Highfill, Baker et al. 2019, Mabry, Cao et al. 2025, Philyaw, Titos et al. 2025), and functional tolerance(Ghezzi and Atkinson 2011, Rigo, Filošević et al. 2021).

The expression of behavioral phenotypes following early drug exposure is well-established in *Drosophila*. Acute exposure to cocaine or methamphetamine induces dose-dependent hyperlocomotion, stereotypic grooming, enhanced courtship, circling, tremors, spasmodic activity, and akinesia—mirroring mammalian acute exposure *via* conserved mechanisms that elevate synaptic DA(McClung and Hirsh 1998, Bainton, Tsai et al. 2000, Andretic, Van Swinderen et al. 2005, Chang, Grygoruk et al. 2006, Hamilton, Belovich et al. 2014, Belovich, Aguilar et al. 2021, Shekar, Mabry et al. 2023, Mabry, Cao et al. 2025). These behavioral readouts have been used in the past for measuring naïve sensitivity, where genetic variation in pathway components such as DAT, Dop1R1, and circadian regulators produces reproducible differences in initial drug response(Chang, Grygoruk et al. 2006, Cartier, Hamilton et al. 2015, Highfill, Baker et al. 2019, Baker, Carbone et al. 2021, Belovich, Aguilar et al. 2021). Sensitization experiments demonstrate heightened responsiveness from repeated administration, escalating locomotor activity in assays like the FlyBong with intermittent vaporized dosing(Andretic, Chaney et al. 1999, Li, Chaney et al. 2000, Filošević, Al-Samarai et al. 2018, Filošević Vujnović, Saftić Martinović et al. 2023). Preference paradigms (CAFÉ, FRAPPE, FLIC, and related two-choice assays) show concentration-dependent voluntary selection of drug-laced solutions, often overcoming initial aversion(Peru Y Colón De Portugal, Ojelade et al. 2014, Butts, Ojelade et al. 2019, Highfill, Baker et al. 2019, Belovich, Aguilar et al. 2021, Shekar, Mabry et al. 2023, Mabry, Cao et al. 2025). Furthermore, functional tolerance is evidenced by reduced behavioral responsiveness following repeated drug exposure and has been documented in FlyBong experiments and investigated heavily in the context of alcohol abuse(Rigo, Filošević et al. 2021, Filošević Vujnović, Saftić Martinović et al. 2023).

Nevertheless, challenges persist in fly models, particularly the lack of robust, high-throughput paradigms for resolving the progressive changes in drug interactions that characterize the escalation phases of AUD involving bingeing, craving, and escalation of drug interactions, that are Diagnostic and Statistical Manual of Mental Disorders (DSM-5) criteria for diagnosis of addiction. Here, we detail key advancements in technology to facilitate scalable, robust, high-throughput paradigms for modeling “bingeing”, “craving”, and “escalation” of AMPH interactions in flies.

## Materials and Methods

### Ethical Approval

Flies were housed on cornmeal–molasses medium (Nutri-Fly) at 25 °C, 12:12-h light–dark, containing food and water except during 17-h food deprivation, during which water was provided on 1% agar. Flies were anaesthetized with inhaled 100% CO₂ for handling and euthanized by submersion in 70% ethanol.

### Drosophila Rearing and Stocks

All *Drosophila melanogaster* lines were maintained on standard cornmeal-molasses fly food (Nutrifly) at 25°C under a 12:12-h light-dark schedule. The Canton-S wild-type strain was used for all experiments. Age matched virgin male flies (3–5 days after eclosion) were used for behavioral assays.

### DDIA: Device Design

The device was engineered as a high-throughput platform for quantifying voluntary drug interactions in *Drosophila melanogaster* with high temporal resolution, building on principles from the FLEA(Mishra, Yang et al. 2021). Schematics for the FLEA were obtained from the Rothenfluh group(Mishra, Yang et al. 2021) and initially manufactured. However, challenges in power distribution artifacts, leak currents, cross-channel interference, and suboptimal grounding necessitated a design refinement to ensure stability for multi-day experiments. Complete DDIA device documentation are available including: circuit schematics and board files, bill of materials, CAD files for all printed and machined components with dimensions, step-by-step assembly protocols, a user workflow guide, the MATLAB analysis package, and a video demonstrating device construction, loading, and operation is deposited in a public repository at https://github.com/DrosophilaDrugInteractionAssay, in agreement with NIH data-sharing policy. An abbreviated fabrication, assembly and operation protocol is given below.

### DDIA: Data Acquisition and Analysis

Data were streamed as an analogue signal directly from the operational amplifier to an Arduino Mega microcontroller for analog-to-digital conversion at 10 Hz per channel. Raw data was compiled into time-stamped 2-min CSV files for storage. Preprocessing corrected the microcontroller timing errors, including delays, lags, and duplication errors, which affected <3% of data points. The most common error involved consecutive duplicated timestamps of data in the samples followed by a gap in the timestamp’s series that corresponds to the duration of the duplicated timestamps (typically occurs at the startup of the device). These timestamp errors were identified as consecutive samples with non-increasing time and were assigned to samples with values averaged across the duration of the duplication that fit onto a uniform time grid at 10 samples per second (sampling rate). Gaps of 5 samples or more accounted for less than 0.1% of data points. Following this, a median baseline subtraction was performed across a 30-minute sliding window: for each sample the median of the surrounding 30-minute window was computed and subtracted, which removes rare circumstances of slow drift and leak-driven floating baselines. The window length was chosen to be long relative to the longest interaction bouts observed (tens of seconds), so that no interaction event contributes to its own baseline. The processed data were then labeled by fly for each consecutive day. Flies that escaped chambers were excluded for the remainder of the experiment; instances of well leaks that generated significant floating baselines (above 0.7 volts for more than 20 minutes) were also excluded for certain days, and outliers were excluded using Grubb’s outlier test (α = 0.1) within each metric per day in each experiment prior to normalization. The full analysis pipeline, including all threshold and window parameters is available on GitHub link provided above.

Interactions were quantified as upward transitions of the baseline-subtracted, pre-processed signal trace through a 50 mV threshold. The threshold sits well above the residual noise floor of the amplified divider node measured with an open channel, so that every deflection scored as an interaction reflects a conductive contact between the fly and food well. Interaction bouts were defined as bursts of interactions separated by breaks longer than 5 seconds as adopted from the FLEA platform (Mishra, Yang et al. 2021).

All metrics were normalized within each experiment. We calculated, for each metric, the AMPH or VEH condition mean on day 1 and divided every other value in either the VEH or AMPH condition, including day 1, by this day 1 mean. Day 1 means were never significantly different across experiments, and the variance of the day 1 data’s distribution is preserved using this method. This procedure is used to mitigate batch effects that contribute to variance when the data are pooled while allowing for relative comparisons across replicates.

### DDIA: Detailed Device Fabrication, Assembly, and Operational Protocol Mechanical Components and Fabrication

The device is built around a hand-machined aluminum baseplate tapped with 6-32 threads that accept 6-32 × 2-inch screws running through the full device stack. Beyond its mechanical role, the baseplate doubles as the shared high-side potential of the detection circuit. The liquid-food trough, which holds the wells that flies interact with, is printed in clear resin on a Formlabs Form 3 SLA printer and cured for 30 minutes post-wash; resin was chosen over filament for this component because well geometry must be dimensionally precise and leak-tight at the O-ring interface. The outer case and the behavioral chambers that house individual flies are printed in PLA on standard FDM printers, which is adequate for their structural role. The outer case is designed to press-fit with the behavioral chambers so that flies can be loaded and unloaded under CO₂ anesthesia without disturbing the underlying electronics or liquid wells.

### Detection Circuit

The detection circuit is intentionally minimal: each well is one leg of a voltage divider formed between the aluminum baseplate (held at 3 V, high side) and a 20 MΩ sense resistor to ground. The 20 MΩ value was selected empirically by comparing fly interaction behavior across a range of sense resistances to ensure the sensing current remains below the perceptual threshold of the fly — that is, the flies behave as though no current is present. When a fly bridges the gap between the baseplate-coupled food and the well electrode, the divider node voltage rises with conductive contact, producing the characteristic interaction deflections recorded in the output. During device development, the detection circuit was characterized by substituting fixed resistors spanning 1MΩ to 1GΩ in place of a fly, which represents the full range of resistances involved in a fly interaction. Indeed, the divider-node voltage varies monotonically with the resistance presented to the circuit, according to the divider relationship in Eqn. 1, where V_signal_ is the node voltage prior to amplification:

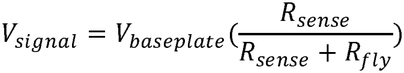

In other words, signal amplitude reports the conductance between the liquid food and the recording electrode, which tracks how a fly is engaged with the well at a given time. Therefore, when there are more parallel conductance paths created, it produces larger a signal.

The divider node output is read out by a CMOS operational amplifier configured as a non-inverting amplifier with 2× gain, operating on a 6 V supply. This amplifier does not influence the shape of signal characteristics and simply doubles the divider output voltage. The PCB is an 8-layer board incorporating bypass capacitors, extensive grounding planes, and strategic isolation around the high-impedance sensing nodes to reject environmental noise. Nevertheless, experiments are carried out in a Faraday cage to further prevent EMF interactions that otherwise raise the noise level. Joints are implemented as a mix of hand-soldered connections for permanent traces and screw-terminal electrical sockets for components that must be swapped during disassembly, cleaning, and reassembly cycles. The raw amplified analog signal from each well is routed directly — without bussing or multiplexing — to an individual input on an Arduino Mega microcontroller, which performs analog-to-digital conversion and streams time-stamped samples to a host computer for real-time visualization and storage at 10 Hz.

### Assembly Sequence

Assembly proceeds from the baseplate upward. First, a rectangular O-ring is stretched around the perimeter of the liquid-food trough, compressed, and seated into the corresponding groove against the aluminum baseplate; the compression of this O-ring is what provides the liquid-tight seal for each well. Second, the PCB is press-fitted onto the top of the trough such that the well electrodes on the underside of the PCB are aligned with the wells in the trough. Third, the full stack (baseplate + trough + PCB) is secured together by driving 6-32 × 2 inch screws through the PCB and trough into the tapped holes in the baseplate. Once the stack is drilled together, the trough must be pressure-tested for leaks three separate times by filling each well with water and observing for seepage at the O-ring interface; any well that leaks must be disassembled and re-seated before the device is used for experiments, because even slow leaks will compromise baseline stability during multi-day recordings. Finally, the assembled electronic stack is loaded into the PLA outer case, connected to the Arduino recording circuit using screw-terminal electrical sockets, and the behavioral chambers are press-fit onto the top to complete the device in its experiment-ready configuration.

### Pre-Experiment Preparation and Leak Management

Liquid-food solutions should be loaded into the wells at least 20 minutes before the experiment starts. This delay is not arbitrary — freshly loaded solutions develop small bubbles at the air-liquid-electrode interface that, if not resolved, can grow into fluid leaks during the recording session and compromise signal integrity. During this settling period, wells should be observed and any visible bubbles aspirated out using a fine needle or aspirator pipette. In practice, careful observation and proactive aspiration of wells to prevent leaks is the single most important operational skill for maintaining device integrity; leaks that develop mid-experiment are the most common cause of unusable channels. Prior to each experimental measurement, signal integrity is additionally validated by substituting a 33 MΩ resistor to confirm that each channel produces the expected divider-node voltage. In our hands, this resistor value corresponds to a very strong fly-liquid food interaction.

## Statistical Analysis

Data were analyzed using GraphPad Prism (version 9.0; GraphPad Software, Boston, MA). To evaluate the effects of experimental condition (sucrose vs. AMPH) and time (days 1–5), a mixed-effects model was used. This model is equivalent to a two-way repeated-measures ANOVA, but uses a mixed-effects approach (restricted maximum likelihood, REML) to accommodate missing values, with a random intercept fit for each subject. Analyses were performed on normalized metrics. Pairwise comparisons were conducted using Tukey’s multiple comparisons test, which controls the family-wise error rate. To test directly whether the total amount of interaction increases progressively across exposure days, the group mean of this metric was additionally regressed across days 2–5 for each condition separately, with mean of the day 2 group taken as the y-intercept; the resulting slopes were then tested against a slope of zero as well as compared between conditions using an F test for equality of slopes.

Throughout the manuscript, N denotes the number of freely behaving individual flies, each of which contributes one value per metric per experimental day and is followed across all 5 experimental days. Figures 2–5, panel A displays a violin plot whose contours are set by the individual flies, including those at the minimum and maximum, with the central line marking the median and the flanking lines the 25th and 75th percentiles.

**Figure 1.**
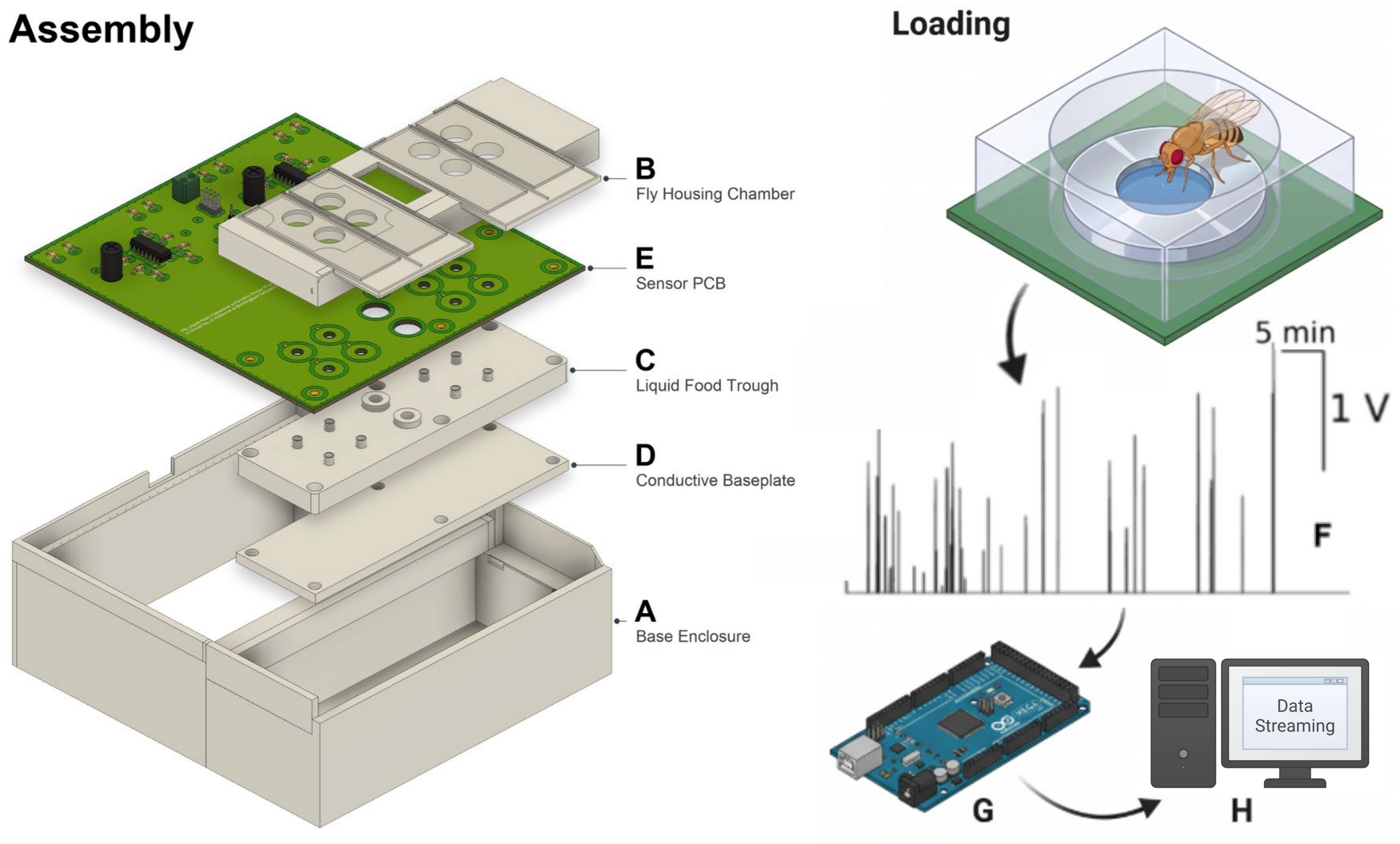
Assembly, loading, and data streaming of the DDIA Platform. The DDIA device is a high-throughput platform for quantifying voluntary drug interactions in *Drosophila melanogaster*. **Assembly:** Schematic of Device. The device consists of a base enclosure (**A**), individual fly housing chambers (**B**), both printed in PLA; and liquid-food troughs designed in Fusion 360 and resin printed (**C**); a hand-machined aluminum conductive baseplate that supplies the 3 V high side input voltage of the detection circuit (**D**); mounted over a custom 8-layer sensor printed circuit board (PCB) housing the detection and signal amplification circuitry (**E**; assembly instructions and full circuit schematics available in Materials and Methods and GitHub.com). **Loading:** Individual virgin male Canton-S flies (3–5 days old) are loaded into recording wells, where they have access to a sucrose solution containing either vehicle (VEH) or 500 µM AMPH. Each contact between the fly and the sucrose solution closes a circuit through the sense resistor (20 MΩ), generating a detectable change in voltage. **Data Streaming:** During interactions the fly acts as a variable resistor in a voltage divider generating a signal voltage. The generated signal voltage from the fly interaction is amplified using an CMOS operational amplifier (LMC660). A representative 1-h trace is presented in (**F**). The analog signal is streamed from the amplifier to an Arduino Mega microcontroller (**G**) for analog-to-digital conversion and transmitted via UART to a Python program at 10 Hz for plotting and compilation into time-stamped 2-min CSV files for downstream processing (**H**). Assembly and user-workflow instructions available in Materials and Methods and GitHub.com.

**Figure 2.**
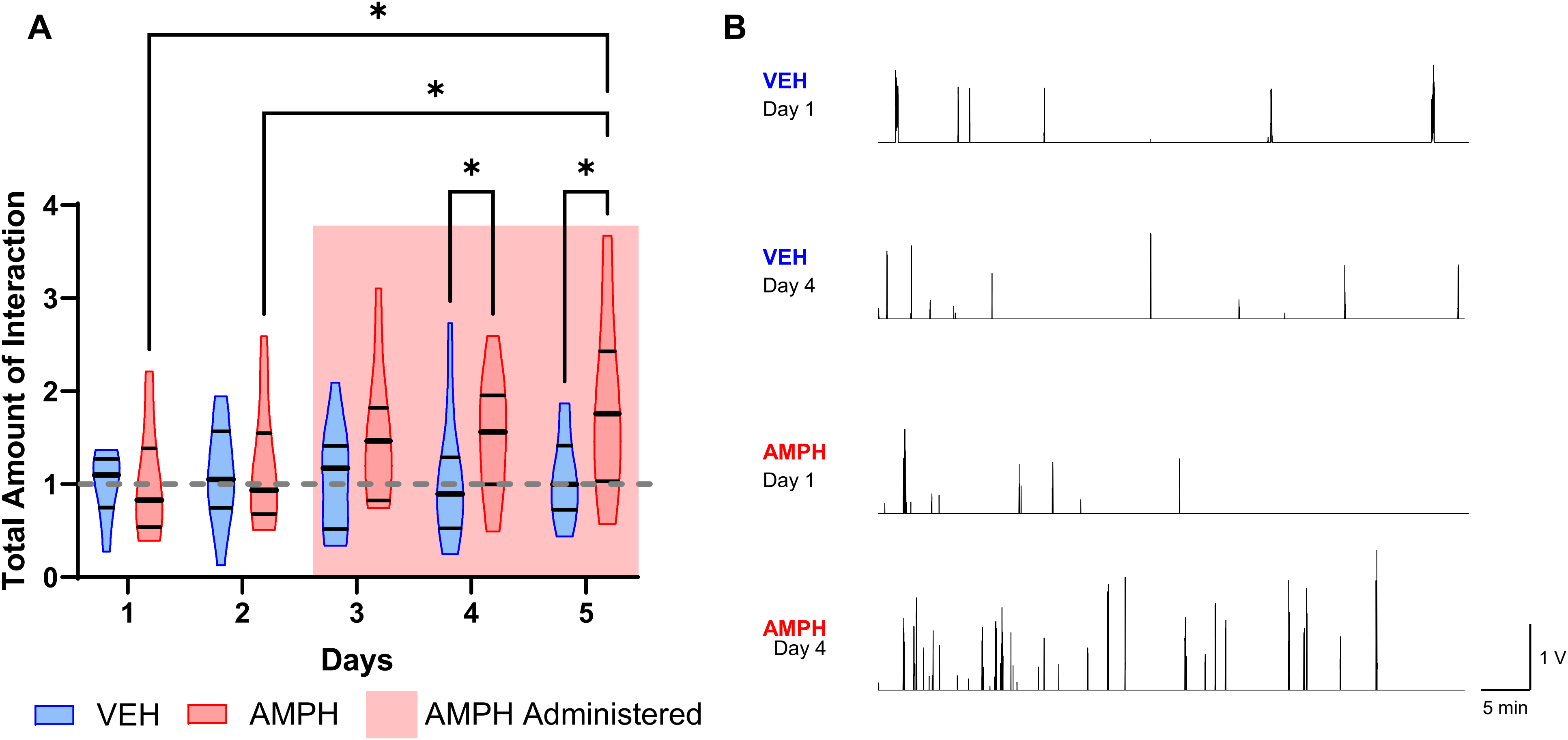
AMPH exposure causes an increase in the total amount of interaction. The total amount of interaction is defined as the integral of all signals above threshold (see Materials and Methods) within each experimental day. VEH controls remained stable across all 5 days. In flies exposed to AMPH (days 3–5), the total amount of interaction increased progressively relative to days 1-2, with 1.47-, 1.52-, and 1.83-fold increases on days 3, 4, and 5 (day 1 vs. day 5, * = P = 0.0384; day 2 vs. day 5, * = P = 0.0320). The total amount of interaction in flies exposed to AMPH was also significantly different to the one calculated for flies exposed to vehicle (AMPH vs. VEH: day 4, * = P = 0.0401; day 5, * = P = 0.0137). Data were collected from three independent experiments (N = 9-14/group), analyzed by two-way mixed-effects model with Tukey’s multiple comparisons test (**A**). Representative 1-h recordings from the same fly on the indicated days (**B**).

**Figure 3.**
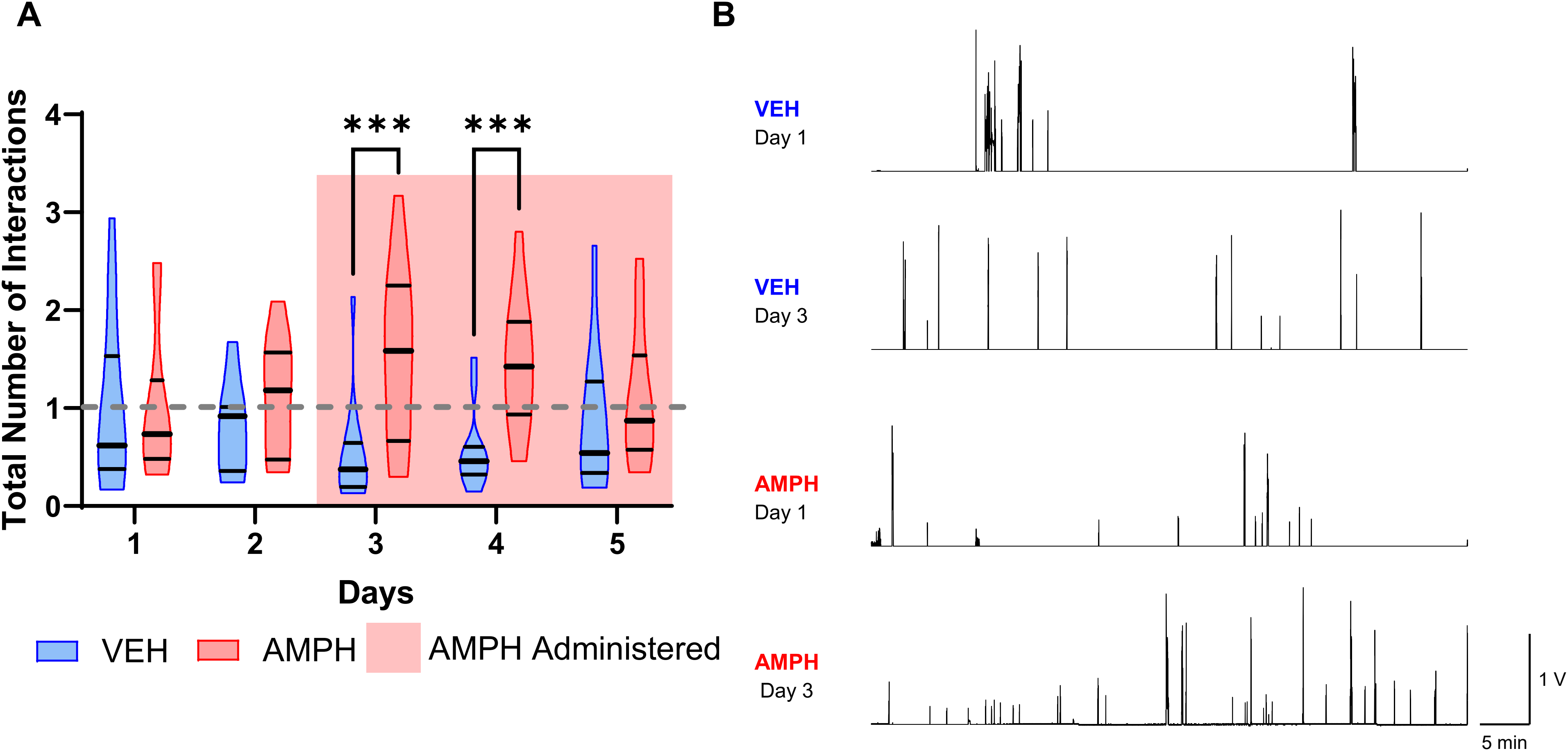
**Flies undergoing repeated AMPH exposure show increases in total number of interactions**. Total number of interactions (count of transitions from below to above threshold within the experimental day) remained stable in VEH controls across all 5 days but was significantly different from that of the AMPH group. Between-group comparisons (AMPH vs. VEH) showed significance on day 3 (*** = P = 0.0005) and day 4 (** = P = 0.0013). Data were collected from three independent experiments (N = 11-14/group), analyzed by two-way mixed-effects model with Tukey’s multiple comparisons test (**A**). Representative 1-h recordings from the same fly on the indicated days (**B**).

**Figure 4.**
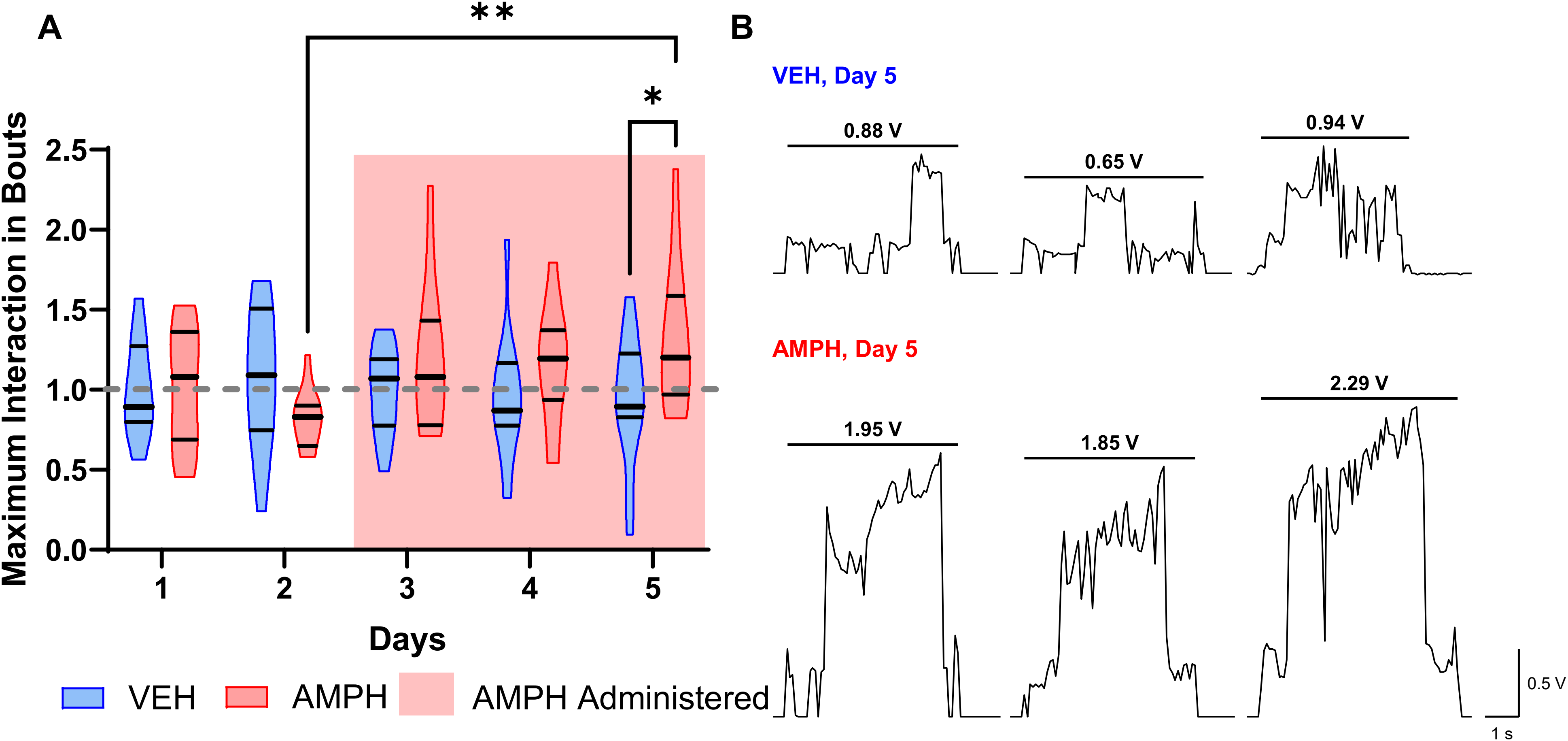
AMPH exposure increases the maximum interaction within bouts. The maximum interaction within bouts was quantified by determining the food interaction with the highest signal amplitude for each interaction bout and then averaging those maximum interactions for each experimental day. This metric remained stable for VEH controls across all 5 experimental days. However, in flies exposed to AMPH, this metric reached a significant difference on day 5 (day 2 vs. day 5, ** = P = 0.0051). The AMPH group also displayed a significant difference from the VEH control group on day 5 (AMPH vs. VEH; day 5; * = P = 0.0186). Data were collected from three independent experimental replicates (N = 12-14/group) analyzed by two-way mixed-effects model with Tukey’s multiple comparisons test (**A**). Representative single interaction bouts recorded on day 5 for VEH (top) and AMPH (bottom) with the maximum signal amplitude of each bout (**B**).

**Figure 5.**
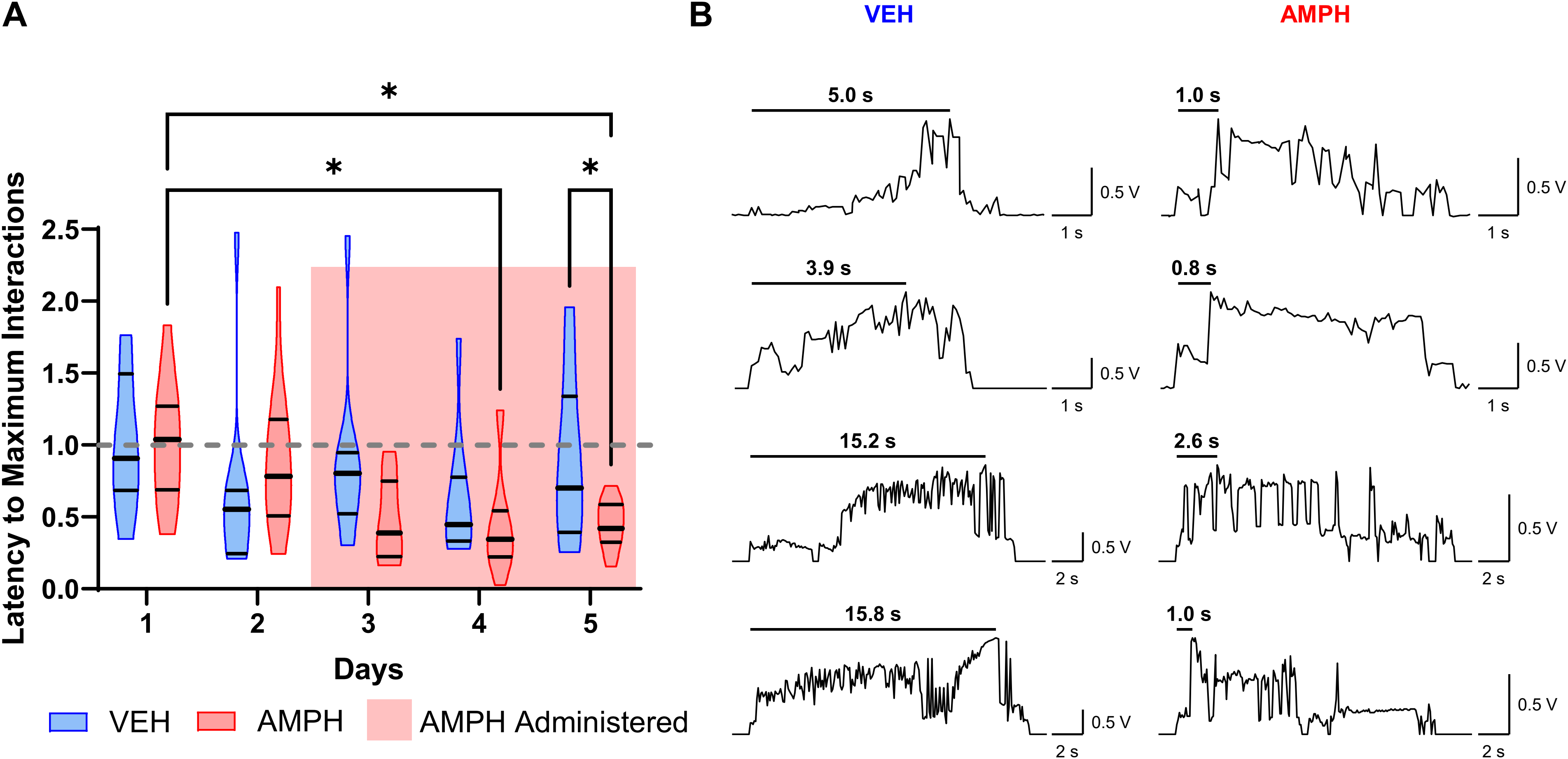
AMPH exposure decreases the latency to maximum interaction within bouts. The latency to maximum interaction within bouts was defined as the average of the time elapsed from the first interaction within a bout to the interaction with the highest signal amplitude across the bouts of each experimental day. On day 4 and day 5, AMPH exposure significantly shortened this metric relative to day 1 (day 1 vs. day 4, * = P = 0.0330; day 1 vs. day 5, * = P = 0.0303). On day 5, flies exposed to AMPH also displayed a latency to maximum interaction that is significantly shorter than that observed in VEH control flies (AMPH vs. VEH: day 5, * = P = 0.0236). VEH control flies displayed no significant difference across experimental days. Data were collected from three independent experimental replicates (N = 8-14/group) analyzed by two-way mixed-effects model with Tukey’s multiple comparisons test (**A**). Representative single interaction bouts recorded on day 5 for the VEH group (left) and the AMPH group (right). The value above the horizontal lines represents the time elapsed from the start of the bout to the point where the signal amplitude reaches its maximum (**B**).

## Results

The DDIA has been designed to enable multi-day experiments to capture escalation, bingeing, and craving of AMPH interactions as a novel *Drosophila* phenotype. The circuit schematics were developed by re-engineering the FLEA platform. However, it has a refined 8-layer PCB design to enhance signal reliability and mitigate power distribution artifacts, leak currents, cross-channel interference, and suboptimal grounding to enhance consistency in multi-day experiments. The multi-day experiments were made possible by the design of specialized mechanical components to allow the insertion/extraction of the flies from the experimental chambers (Figure 1; see also Materials and Methods for assembly instructions).

*Experimental Paradigm:* Virgin male Canton-S flies were collected and age-matched (3–5 days old) before beginning of the experiment. The DDIA is a single-fly, single-choice assay whereby 8 flies are run in each device, and each fly is individually housed throughout the experiment. The experimental paradigm was conducted over 5 days. Flies were inserted and extracted from the device under brief CO₂ anesthesia. Each day comprised of three phases: a 1-hour recording session beginning at 10 AM, a 6-hour period during which the flies are returned to cornmeal-molasses vials, and a 17-hour food deprivation starting at 5 PM, during which the flies were housed in 1% agar vials. Once the flies are loaded into their chambers, flies have access to 500 mM sucrose solutions containing either vehicle or 500 µM AMPH. On the first 2 days, during the 1-hour experimental session, all flies had access to the sucrose solution only. Beginning on the third day through the fifth day, half the flies continued with the sucrose solution (VEH), while the other half had access to the sucrose solution + AMPH. Thus, days 3, 4, and 5 correspond to the first, second, and third AMPH exposure. To characterize how AMPH changes fly-liquid food interactions, we derived four metrics describing the fly-sucrose interactions and how they intensify in the presence of AMPH.

We first determined the total amount of interaction of each fly with the liquid-food by calculating the integral of all signals above threshold (see Materials and Methods) every experimental day. This metric is a cumulative measure of how much a fly engaged with the liquid food over the course of an experimental session (Fig. 2). The total amount of interaction remained stable in VEH controls across all 5 experimental days. However, the presence of AMPH causes this metric to intensify in magnitude (“escalate”), as compared to day 1-2 within the AMPH group, as well as VEH control on the same day (day 4-5). Additionally, we assessed changes in the total amount of interaction across drug exposures by regressing this metric’s means on experimental days 2–5, using the drug-naive day 2 mean as the y-intercept, for VEH and AMPH treatments (see Methods). The AMPH group showed a significant positive slope (slope = 0.2051; *F*(1, 2) = 33.55, *P* = 0.0285, *R*² = 0.9437), whereas the VEH group was essentially flat and its slope did not differ from zero (slope = −0.01244; *F*(1, 2) = 0.6956, *P* = 0.4920, *R^2^* = 0.2581). In a direct comparison, we also show that the two slopes differ significantly from one another (*F*(1, 4) = 32.06, *P* = 0.0048). Therefore, the presence of AMPH causes the total amount of interaction to increase progressively across repeated exposures.

In addition to increasing the total amount of interaction with respect to VEH control, AMPH also increases the total number of interactions on day 3 and day 4 with respect to VEH (Fig. 3). These data suggest that AMPH, in addition to increasing total amount of interaction (Fig. 2), also increases their interaction frequency with respect to VEH during the earlier stages of AMPH exposures.

Next, we determined whether multiple days of AMPH exposure changes the amplitude of the interactions of the flies with the drug. For each fly, we identified the interaction with the highest amplitude for every interaction bout and then averaged those maximum interactions for each experimental day in a metric called maximum interaction within bouts (Fig. 4). Interaction bouts are clusters of interactions that start when a fly starts interacting with the food ± AMPH and end when the fly stopped interacting with the food for at least 5 seconds(Mishra, Yang et al. 2021). The signal scales with the conductive contact between the fly and the liquid food. Therefore, this metric reports the strongest conductive contact flies make with food ± AMPH. In flies given AMPH, the maximum interaction within bouts significantly increased on day 5 relative to day 2 and is significantly higher compared to VEH controls on day 5. Our data demonstrate that repeated AMPH exposure promotes stronger conductive engagement with the drug-containing food with respect to VEH control.

Next, we measured whether repeated AMPH exposure changes how quickly a fly reaches its highest point of conductive engagement once an interaction bout has begun. To do this, we calculated the latency to maximum interaction within bouts (Fig. 5). The latency to maximum interaction was defined as the average of time elapsed from the time of the first interaction to the time of the interaction with the highest signal amplitude within a bout, taken across all bouts of an experimental day. The presence of AMPH causes this metric to shorten on day 4-5, rendering this metric significantly different from that calculated on day 1 (Fig. 5). This contrasts with what we observed for VEH control flies. Furthermore, on day 5, the latency to maximum interaction calculated for AMPH exposes flies is significantly different form the same metric observed for flies exposed to VEH (Fig. 5). Our data suggest that once the fly interacts with the food containing AMPH, the time needed for the occurrence of the interaction with the highest conductive engagement within a bout is reduced. A heat map summary of AMPH-associated changes across all four DDIA metrics relative to the VEH group within the same day, is presented in Fig. 6.

**Figure 6.**
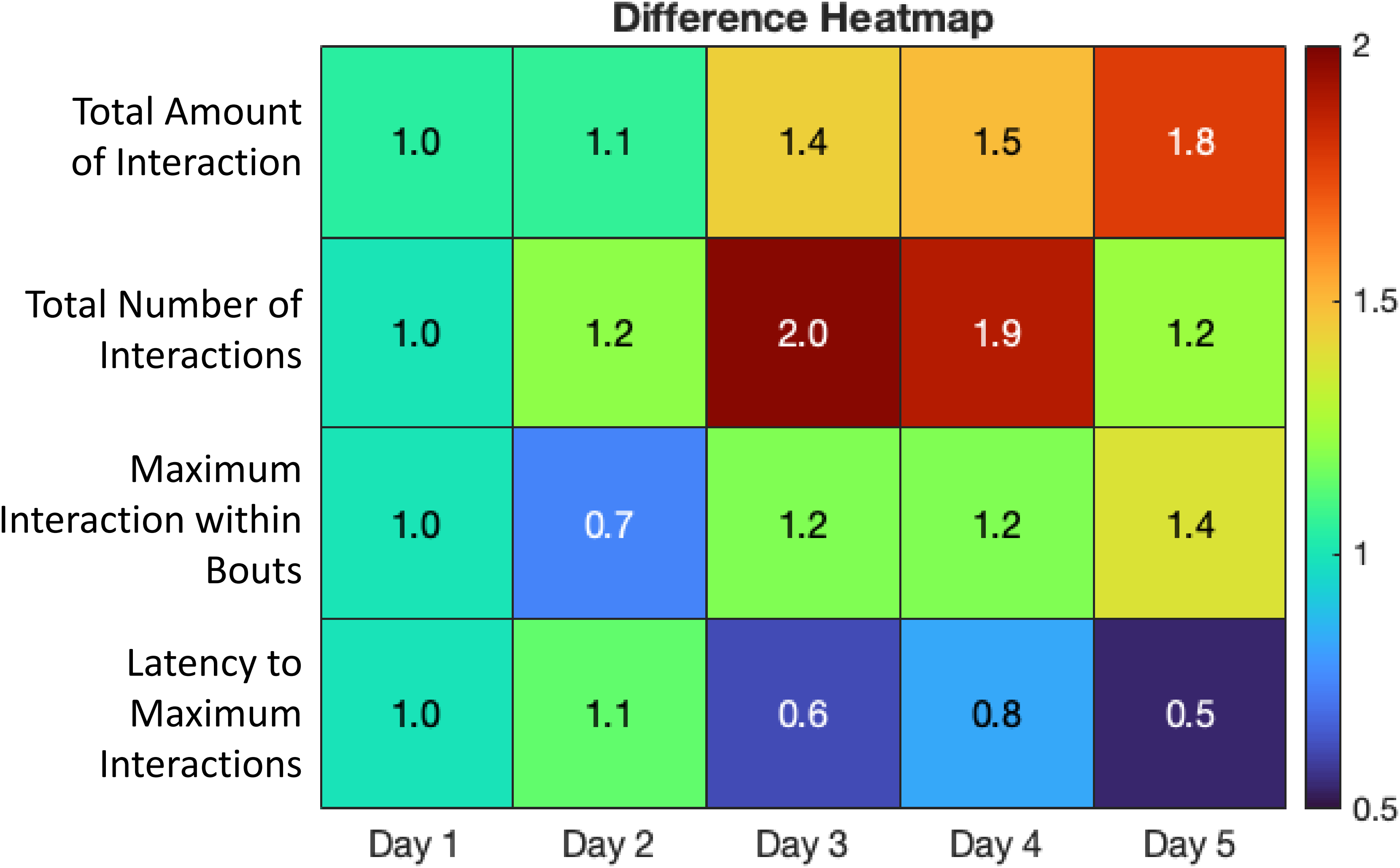
Heat map summary of AMPH-induced changes across all DDIA metrics. Cells display the AMPH group’s average value for each metric on each experimental day, expressed relative to the VEH group on the same day. A value of 1 means the two group averages were identical; values above 1 indicate the AMPH group exceeded VEH, and values below 1 indicate the AMPH group fell below VEH. All values are rounded to 2 significant digits. Metrics shown are the total amount of interaction (Fig. 2), total number of interactions (Fig. 3), maximum interaction within bouts (Fig. 4), and latency to maximum interaction within bouts (Fig. 5). This summary allows the overall trends in AMPH-associated behaviors to be visualized simultaneously across all metrics. Underlying statistics for each metric are reported in the corresponding figure legends.

## Discussion

The DDIA system describes how repeated drug exposures changes how flies interact with AMPH. The changes in AMPH interactions were characterized by multiple interaction metrics. Total amount of interaction or cumulative engagement with the food containing AMPH increased progressively in the AMPH group with each successive drug exposure, and the slope of that increase across exposure days differed significantly from the slope measured in VEH controls. Importantly, this increase was not observed in the VEH control group. These data demonstrate that in flies the engagement with the drug increases over time, possibly suggesting an escalating drug-interaction phenotype. AMPH exposure also led flies to interact with the food more frequently (total number of interactions) on days 3 and 4 with respect to VEH controls, pointing to an increased drug-seeking phenotype.

SUD typically involves compulsive, high frequency consumption of the drug within limited periods of time(Minoyan, Hoj et al. 2025). The definition of a binge episode is not standardized. Typically, a binge episode refers to use of a drug at a ‘greater-than-usual’ frequency or intensity(Minoyan, Hoj et al. 2025). Thus, we aimed to describe whether AMPH enhances the maximum interaction within bouts as a proxy for quantifying the most intense conductive engagement in an interaction bout with drug-laced food throughout a session. We determined that AMPH exposure significantly increased the maximum interaction within bouts on day 5, while flies exposed to VEH did not. This data supports the notion that the conductive engagement of the flies with the drug intensifies when the fly is repeatedly exposed to AMPH, in addition to becoming more frequent, suggesting the expression of a binge-like behavior.

Drug craving is defined as an urge to continue substance abuse. Cravings in substance abuse and addiction are intense and overwhelming desires or urges to use a specific substance. In animal models, craving is determined, among others, by how urgently an animal moves to the drug once the drug is available (Ben-Shahar, Posthumus et al. 2008, Ettenberg 2009). Thus, we calculated the latency to maximum interaction within interaction bouts, which is defined by how rapidly the fly interacts with the drug with the highest strength (highest amplitude) after it had the first drug interaction within bouts. We show that AMPH exposure substantially shortens the latency to maximum interaction on days 4 and 5, suggesting that the flies engage with the drug-laced food more rapidly once the fly has previous exposure to AMPH. This behavioral expression is reminiscent of an increasing urgency to use the drug, which we interpret as craving-like behavior.

In conclusion, DDIA represents a scalable, adaptable platform for modeling psychostimulant addiction in *Drosophila melanogaster*. The DDIA metrics enable researchers to parse more nuanced questions regarding *Drosophila* behavior. In its current iteration, it establishes a high-throughput assay for modeling bingeing-like, craving-like, and escalation-like interactions with AMPH, three core phenotypes associated with AUD. Each of these descriptors is anchored to a single metric: escalation-like change to the progressive increase in the total amount of interaction across exposure days, binge-like change to the increase in maximum interaction within bouts, and craving-like change to the shortening of the latency to that maximum interaction. To allow the overall trends in AMPH-induced behaviors to be visualized simultaneously across all metrics, we also present a heat map summary of AMPH-induced changes across all DDIA metrics (Fig. 6). Future enhancements, such as integrating shock delivery for punishment paradigms or interaction-triggered optogenetic stimulation(Musso, Junca et al. 2019) to mimic drug effects on reward circuits will expand its utility. This adaptability enables screening of additional AUD-associated phenotypes, such as motivation of drug use.

## Abstract Figure

**The *Drosophila* Drug Interaction Assay.** CAD rendering of the assembled DDIA; each fly occupies one chamber above a liquid-food well (**A**). Conceptual schematic of one chamber (not to scale): a fly on the recording electrode bridges the electrode and the liquid food as it engages the well. This interaction will produce a voltage deflection whose amplitude grades engagement (**B**). Four 1-h recordings from one fly: baseline and the first, second and third AMPH exposures, showing how interactions change throughout drug history (**C**). Cartoons illustrating some AUD-associated behaviors describe by our metrics (**D–G**). **D**. Basal interaction. **E**. Increased interaction frequency. **F**. Decreased latency to maximum interaction within bouts. **G**. Increased maximum interaction within bouts.

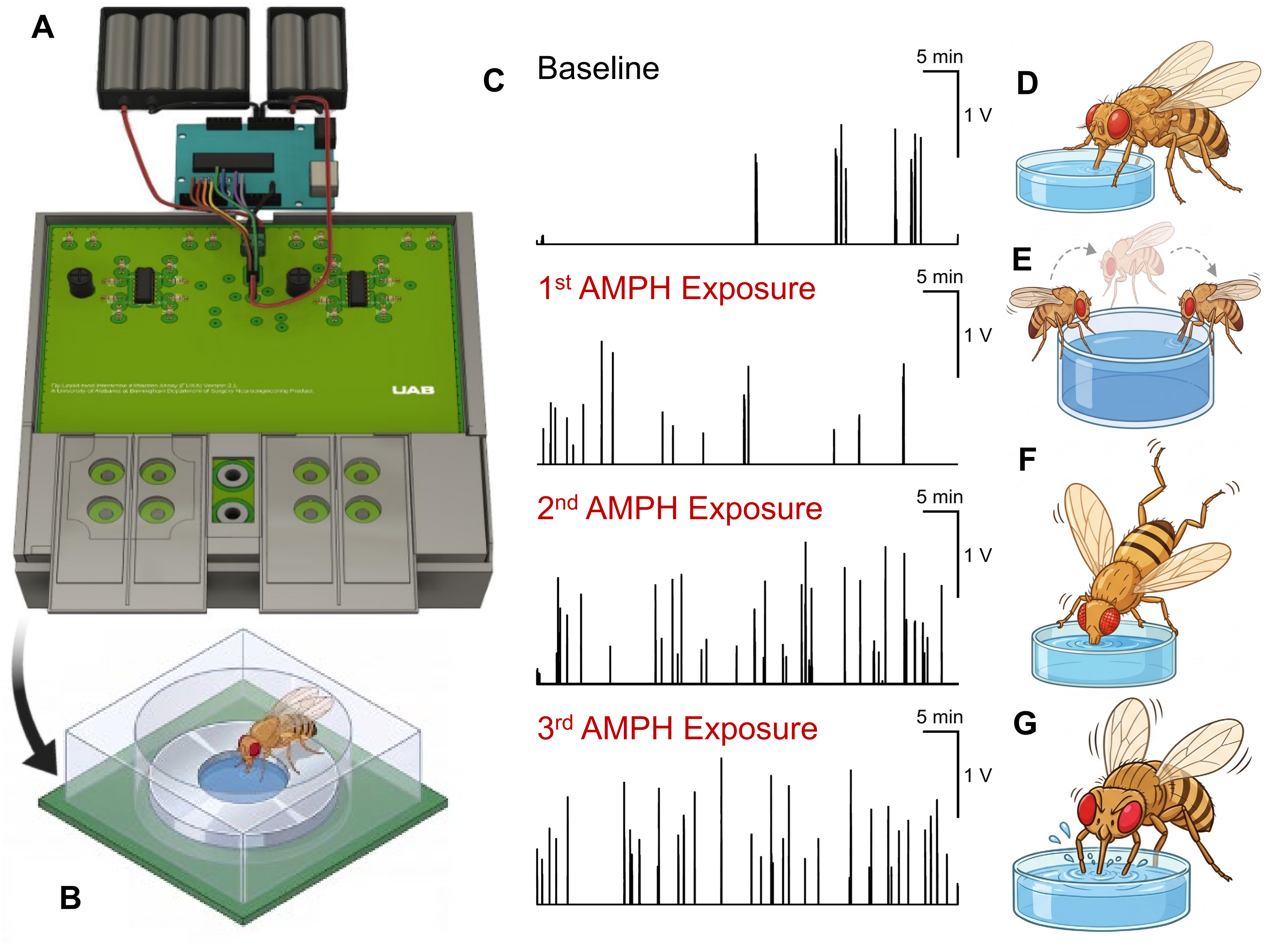

## Abbreviations

AUD: (Amphetamine Use Disorder)
AMPH: (Amphetamine)
DAT: (Dopamine Transporter)
dDAT: (Drosophila Dopamine Transporter)
Dop1R1: (Dopamine Receptor 1)
CRISPR: (Clustered Regularly Interspaced Short Palindromic Repeats)
GAL4/UAS: (GAL4/Upstream Activating Sequence)
FLIC: (Fly Liquid-Food Interaction Counter)
FLEA: (Fly Liquid-Food Electroshock Assay)
GWAS: (Genome-Wide Association Studies)
DA: (Dopamine)
MB: (Mushroom Body)
DDIA: (Drosophila Drug Interaction Assay).

## Additional Information

### Data Availability Statement

The data sets used and/or analyzed are available from the corresponding author on reasonable request. The DDIA assembly information is on GitHub at: GitHub.com/DrosophilaDrugInteractionAssay.

### Generative AI Statement

No Generative AI tools have been used during the preparation of the manuscript. Conflicts of Interest: The authors have declared no conflicts of interest.

## Acknowledgements

The authors thank Adrian Rothenfluh and Puskar Mishra for the original FLEA schematic, and Per Black for helpful discussions about the FLEA application techniques. We thank Blake Wingard’s consultation during the design of the printed circuit board. We also thank Steve Thompson of the UAB Materials Processing and Applications Development (MPAD) Center for machining support for the aluminum baseplates, and John Patrick Boggs of UAB Libraries’ Lister Hill Library 3D Printing lab for resin printing support for the resin trough.

## Author contributions

C.S.R., A.M.C and A.G. designed the experiments, C.S.R and M.B. designed device, C.S.R., H.G., C.H., and B.D. assembled device and performed experiments, and C.S.R. and A.G. wrote the manuscript.

